# Tissue-adaptive silicon-grown microneedles enable minimally invasive bidirectional intracortical interfacing

**DOI:** 10.64898/2026.12.10.772786

**Authors:** Koji Yamashita, Kensei Sakamoto, Tsubasa Nakamura, Jumpei Kawasaki, Sayaki Shimizu, Ko Suzuki, Hinata Sasaki, Rika Numano, Kowa Koida, Takeshi Kawano

## Abstract

Intracortical bioelectronic interfaces enable direct probing of neuronal circuits, but tissue damage and device instability during implantation remain important challenges. Here, we introduce a tissue-adaptive bioelectronic interface based on silicon-grown microneedles that form <5-µm-diameter electrodes integrated into a highly conformable thin-film substrate. Histological analyses showed limited glial responses and neuronal loss around the microneedle electrodes, comparable to those in non-implanted tissue. A scalable 16-channel array with 200-µm pitch enables high-density lateral mapping of intracortical activity in mice, including local field potentials and single-unit activity. The platform also supports electrical stimulation for bidirectional neural interfacing. The tissue-adaptive interface enabled stable chronic neural recordings for up to 316 days, suggesting the feasibility of longitudinal single-unit tracking. This technology establishes a tissue-adaptive platform that shows limited tissue responses and enables stable long-term bioelectronic interfacing with neural tissue, facilitating future implantable neurotechnologies.

## Introduction

Implantable bioelectronic interfaces enable direct probing of neuronal circuits and support neurotechnologies such as brain–machine interfaces (BMIs) and brain–computer interfaces (BCIs) ^1–3^. However, electrode insertion can cause tissue damage, triggering a foreign-body response, neuronal network disruption, and neuronal cell death. Moreover, the formation of an insulating glial scar around the electrode increases the electrode impedance and progressively degrades recording quality over time^4–6^. Therefore, minimizing tissue damage and preserving the native neural microenvironment while maintaining stable electrode–tissue interactions is essential for long-term bioelectronic interfacing.

Quantitatively, needles with diameters >50 µm can cause breaches of the blood–brain barrier (BBB)^7^, while needles miniaturized to ∼20 µm in diameter can still disrupt glial cell networks, triggering the release of proinflammatory cytokines and recruitment of additional activated microglia and reactive astrocytes^8,9^. However, needles with diameters <10 µm can reduce these issues and better preserve neurons^10,11^.

Intracortical bioelectronic interfaces have largely followed two microelectrode design strategies: the “Utah array” ^12,13^ and “Michigan probe” ^14–16^. Compared with the Michigan probe, which enables multisite recordings along a penetrating shank, the Utah array offers advantages of broad lateral cortical coverage through an array of needle electrodes, making it suitable to cortical-activity-based applications^1–3^. However, key challenges for Utah array remain, including thinning (<200 µm) and improving the flexibility of the backplate platform^17^, increasing the recording-site density (<400 µm pitch), miniaturization of needles (<10 µm)^10,18^, and reduction of tissue damage. Achieving stable long-term bioelectronic integration with neural tissue remains a major challenge. Flexible bioelectronic interfaces reduce the mechanical mismatch between implanted devices and neural tissue, enabling chronic recordings over months^19,20^ or even years^21^. However, the insertion of flexible electrodes generally requires temporary mechanical support (such as an insertion shuttle or dissolvable coating), which can cause acute (or ‘initial’) tissue damage, including BBB disruption, glial activation, and neuronal cell loss, thereby disrupting native tissue organization and neuronal networks^22,23^.

To address these limitations, we introduce an intracortical bioelectronic interface based on ultrasmall microneedle electrodes with 5-µm-tip diameters integrated onto a 10-µm-thick flexible thin-film substrate. The scalable architecture supports multiple array configurations with 100- and 200-µm pitches for high-density spatial mapping of intracortical activity. The needle electrodes showed limited neuronal cell loss and glial responses, comparable to those observed in non-implanted tissue. A 16-channel array enabled high-density lateral mapping of intracortical local field potentials (LFPs) and single-unit activity in mice. The device also supported intracortical electrical stimulation. Chronic recordings in mice demonstrated stable recording quality for up to 316 days, with waveform similarity suggesting the feasibility of longitudinal single-unit tracking. Together, these results establish a tissue-adaptive platform that combines limited tissue responses, high-density intracortical interfacing, and stable chronic neural recording.

## Results

### Fabrication of the tissue-adaptive bioelectronic interface

The tissue-adaptive bioelectronic interface, comprising an array of silicon (Si) microneedle electrodes with diameters of <5 µm integrated onto a flexible substrate, was fabricated using vapor–liquid–solid (VLS) growth and subsequent microfabrication processes (Extended Data Fig. 1). Vertically aligned Si microneedles with a height of 400 µm and tip diameter of ∼2.2 µm were grown from patterned gold (Au) catalyst sites (Fig. 1a) ^24–26^. After depositing the first parylene layer (5 µm), metal interconnections consisting of an Au layer and titanium (Ti) adhesion layer were formed and encapsulated with a second parylene layer (5 µm), leaving the microneedle tips exposed. The fabricated device was then released from the grown Si substrate while fracturing the bases of the microneedles, yielding high-aspect-ratio microneedle electrodes integrated onto a flexible parylene film (Figs. 1b, c). This scalable fabrication strategy enabled multiple device configurations, including single-channel, 4-channel (1 × 4, 100-µm interelectrode pitch), and 16-channel (4 × 4, 200-µm pitch) arrays (Fig. 1d).

**Fig. 1:**
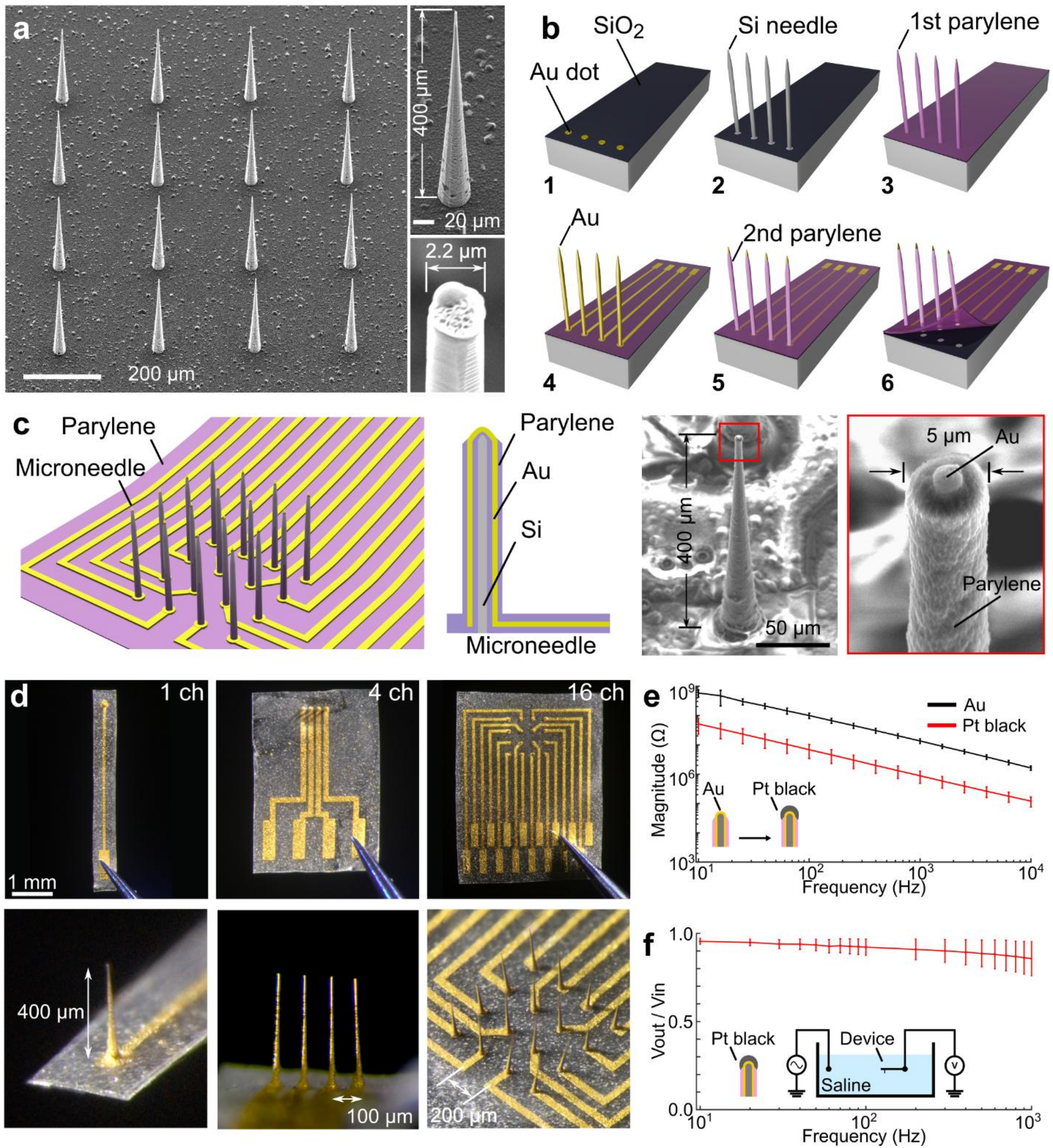
Scalable fabrication of vertically aligned Si microneedle electrodes integrated into flexible parylene film substrates. **a**, Batch fabrication of vertically aligned Si microneedles by VLS growth, yielding 400-µm-long Si microneedles with a tip diameter of ∼2.2 µm on a Si substrate. **b**, Schematic of the fabrication process. **c**, Schematic of the microneedle electrode array (left), cross-sectional view of a microneedle (middle), and scanning electron microscopy images of a fabricated microneedle electrode (right). **d**, Photographs of fabricated single-channel, 4-channel (1 × 4), and 16-channel (4 × 4) microneedle electrode arrays. **e**, Impedance magnitudes of Au-tipped microneedle electrodes measured in saline before and after Pt black plating of the needle tips (mean ± SD, *n* = 16 electrodes). **f**, O/I signal amplitude ratios of Pt black-tipped microneedle electrodes measured in saline (mean ± SD, *n* = 16 electrodes).

Electrical characteristics of the fabricated device were evaluated in saline solution. The impedance magnitudes of Au-tipped microneedle electrodes ranged from 1.6 ± 0.3 to 580 ± 160 MΩ (13 ± 2 MΩ at 1 kHz) (mean ± standard deviation—SD, *n* = 16 electrodes) at 10 – 10,000 Hz (Fig. 1e, black line). This impedance represents the metal (Au)–electrolyte (saline) interface properties. Plating the needle tip with a low impedance material of platinum (Pt) black reduced the impedance^27,28^. Pt-black-tipped Si microneedle electrodes showed an order-of-magnitude reduction in impedance, ranging from 120 ± 50 kΩ to 50 ± 30.0 MΩ (850 ± 400 kΩ at 1 kHz) (mean ± SD) (Fig. 1e, red line). The output/input (O/I) signal amplitude ratio of the Pt-black-tipped microneedle electrodes in saline exceeded >0.85 (−1.4 dB) across the frequency range (Fig. 1f). These electrical characteristics demonstrate sufficiently low impedance and signal transmission performance of the fabricated microneedle electrodes, supporting their use for subsequent in vivo neural recording and stimulation.

### Immunohistochemical analysis

Because tissue damage is a major limitation to the long-term performance of implantable bioelectronic interfaces, we first evaluated the biological response to the Si microneedle electrodes prior to functional validation. We performed immunohistochemical analyses on implanted cortical tissue to assess the tissue response to implantation. Single-channel Si microneedle electrodes were individually implanted in the primary visual cortex (V1) of each mouse, whereas 50-µm-diameter tungsten wires were implanted in the contralateral hemisphere as comparative controls (Fig. 2a). The microneedle penetrated the dura mater and cortical tissue, without requiring removal of the dura mater, thereby reducing the risk of tissue damage and infection. No appreciable bleeding was observed during penetration, consistent with the ultrasmall needle diameter ^29^. In addition, a sham group that underwent craniotomy without electrode implantation served as the surgical control. Figure 2b shows representative confocal microscopic images (tangential to the cortical surface) of NeuN (neuronal nuclei) labeling in tissue 30 days after implantation of the tungsten wire and Si microneedle electrode, respectively, with DAPI nuclear staining (Extended Data Fig. 2). Quantitative analysis of neuronal cell counts as a function of distance (10 µm intervals) from the center of each implanted electrode revealed a significant reduction in neuronal density both around the tungsten wire and within the volume occupied by the wire, whereas neuronal density in the Si microneedle group was comparable to that in the sham group (*n* = 2 mice for tungsten wire, *n* = 3 mice for Si microneedle, and *n* = 3 mice for sham, Fig. 2c). To evaluate acute microglial responses to electrode insertion, Iba1 (microglia) labeling was performed 4 days after implantation (Fig. 2d). Figure 2e shows the Iba1 intensity as a function of distance from the electrode surface, indicating significantly elevated microglial response around the tungsten wire, whereas the Si microneedle and sham groups were comparable (*n* = 3 mice for each group). Astrocytic responses were evaluated by glial fibrillary acidic protein (GFAP) labeling 14 days after implantation (Fig. 2f).

**Fig. 2:**
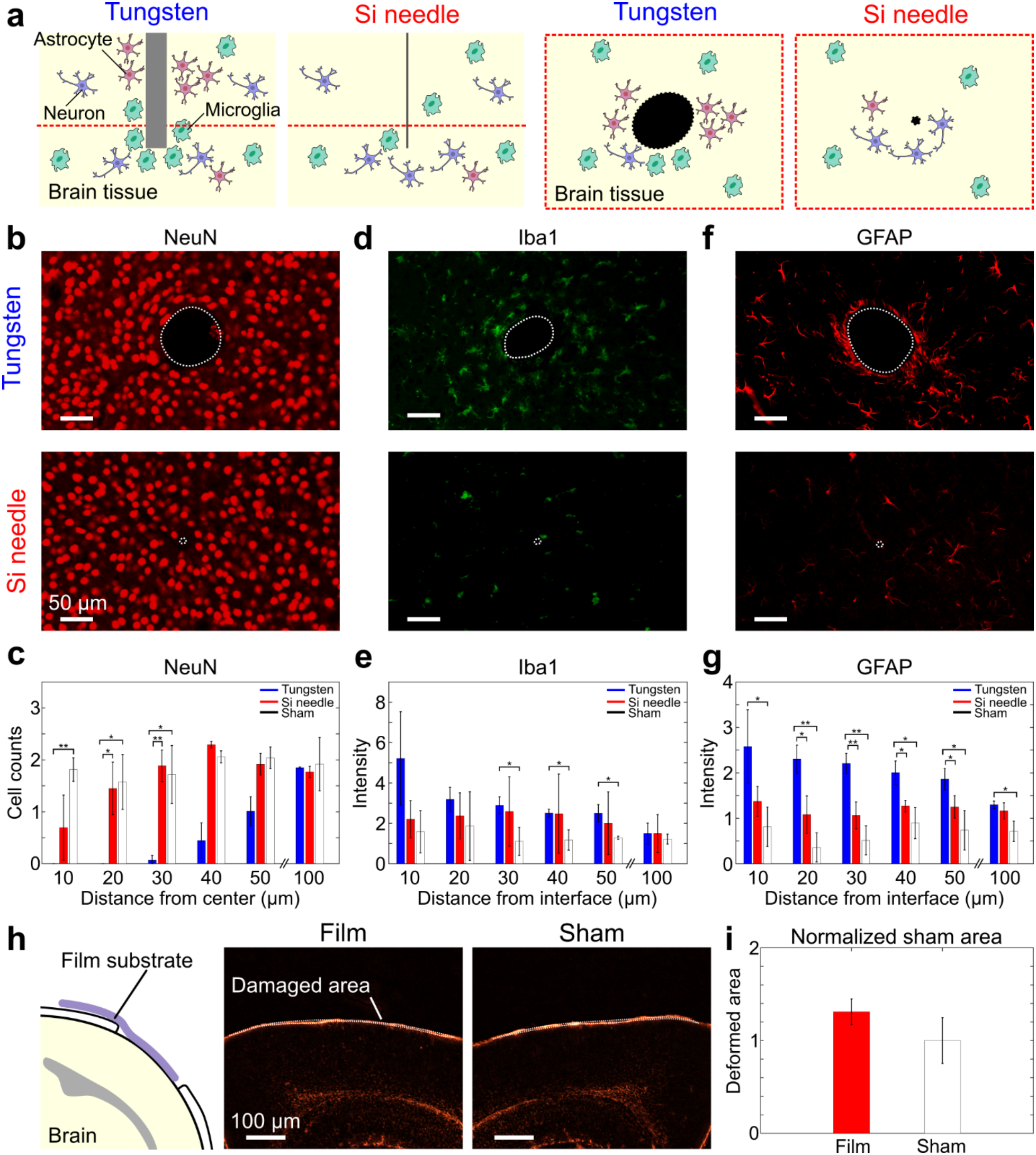
Histological comparison of cortical tissue following implantation of Si microneedle and tungsten wire electrodes. **a**, Schematics of coronal (left) and tangential (right) sections of the cortex following implantation of tungsten wire and Si microneedle electrodes. **b**, Confocal images of NeuN-labeled cortical tissue (tangential sections) 30 days after electrode implantation. **c**, Quantification of neuronal cell counts (*n* = 2 mice for tungsten wire, *n* = 3 mice for Si microneedle, and *n* = 3 mice for sham). **d**, Confocal images of Iba1-labeled cortical tissue (tangential sections) 4 days after implantation. **e**, Quantification of microglial Iba1 fluorescence intensity (*n* = 3 mice for each group). **f**, Confocal images of GFAP-labeled cortical tissue (tangential sections) 14 days after implantation. **g**, Quantification of astrocytic GFAP fluorescence intensity (*n* = 3 mice for each group). **h**, Schematic of the flexible film substrate during implantation (left). Confocal images show GFAP-labeled cortical tissue (coronal sections) 30 days after implantation of the film substrate or following craniotomy alone (sham). **i**, Quantification of the deformed cortical area (*n* = 3 mice for each group). Asterisks indicate statistical significance: *, *p* < 0.05; **, *p* < 0.01 (mean ± SD, Welch’s *t*-test).

Figure 2g shows the GFAP intensity as a function of distance from the electrode surface, revealing a response pattern similar to that observed for Iba1 labeling, with elevated astrocytic responses around the tungsten wire, whereas the Si microneedle and sham groups remained comparable (*n* = 3 mice for each group). To further evaluate the tissue response to the flexible parylene film substrate independently of the microneedles, GFAP labeling was performed 30 days after film implantation, while sham operations served as the surgical control. Figure 2h shows the representative coronal section of the cortex, indicating no significant accumulation of reactive astrocytes beneath the parylene film, with a response comparable to that observed in the sham group. Quantitative evaluation of the cortical surface deformation, defined as the film-induced damaged area, showed no significant difference between the parylene film substrate and sham groups (*n* = 3 mice, Fig. 2i). Together, these results indicate that the ultrasmall Si microneedles and the flexible parylene substrate showed limited tissue responses following implantation, comparable to those observed in sham-operated controls.

### Acute in vivo neural recording

The recording capability of the tissue-adaptive bioelectronic interface was evaluated through acute in vivo neural recordings in mice. A 16-channel Si microneedle electrode array (4 × 4, 200-µm pitch, covering a 600 × 600 µm^2^ recording area) was inserted into the primary somatosensory cortex (S1B) of a mouse anesthetized with urethane (Fig. 3a). The flexible substrate enabled all 16 electrode sites to conform closely to the cortical surface. Pt black coating reduced the electrode impedance, enabling robust recordings of neuronal activity with a high signal-to-noise ratio (SNR). Figure 3b shows raw data traces (1–1500 Hz) and narrowband-filtered data (500–1500 Hz). Figure 3c shows local field potential (LFP, 1–300 Hz) spectrograms recorded from the 16-channel electrode array. Whisker stimulation to the mouse was applied at 0 s, and spectrograms were baseline-normalized to the pre-stimulus period (−0.1 to 0 s). Spectrogram analysis revealed transient increases in power in the gamma (∼50 Hz) and ultra-high-frequency (>200 Hz) bands following stimulation ^30–32^. The raw traces and spectrograms indicate stimulus-evoked responses with an approximate latency of 20 ms across all channels. These results demonstrate high-density multisite acquisition of intracortical activity, enabling high-spatiotemporal-resolution lateral mapping of cortical activity across a 600 × 600 µm^2^ cortical region with 200-µm electrode pitch. Extracellular action potentials (‘spikes’) were detected on 12 of the 16 electrode channels following bandpass filtering (500–1500 Hz). Spikes were sorted to individual single units by applying a spike-sorting algorithm ^33^. Figure 3d shows representative spike waveforms and their corresponding auto-correlograms (ACGs) of well-isolated single-units. A total of 22 single units were isolated across 12 channels, each exhibiting a clear refractory period. The independence of these single-unit activities was also confirmed by cross-correlograms (CCGs) (Extended Data Fig. 3).

**Fig. 3:**
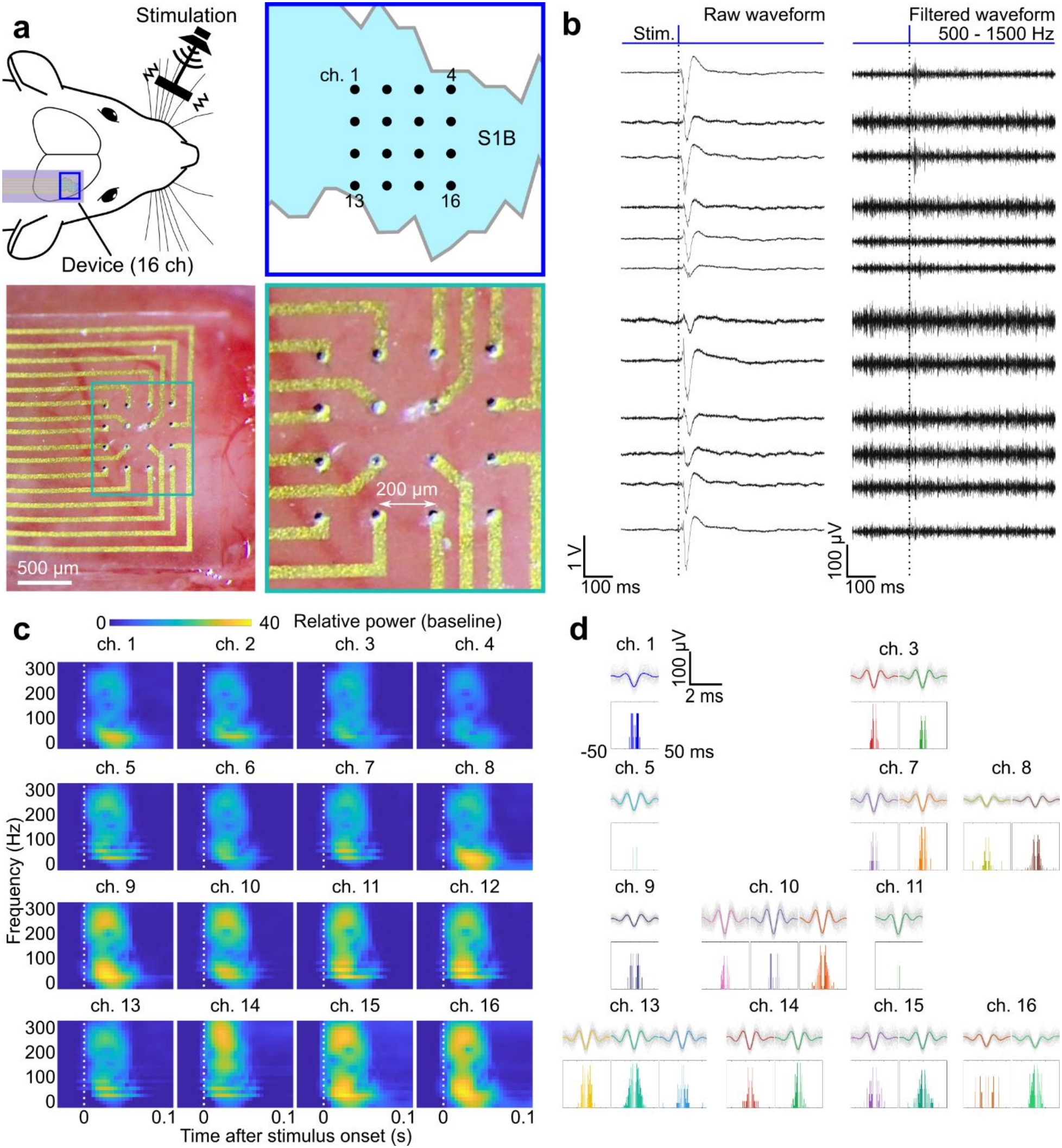
Acute *in vivo* neural recording from the mouse primary somatosensory cortex using a 16-channel Si microneedle electrode array. **a**, Schematic and photographs showing placement of the Si microneedle electrode array in the primary somatosensory cortex (S1B). The 16-channel array comprised 400-µm-long microneedle electrodes with 200-µm pitch, covering a 600 × 600 µm^2^ cortical area. **b**, Representative raw traces (1–1500 Hz) and corresponding bandpass-filtered traces (500–1500 Hz) recorded from the 16-channel array. **c**, Baseline-normalized LFP spectrograms (1–300 Hz) recorded across the 4 × 4 electrode array during mouse whisker stimulation. **d**, Representative high-pass-filtered (500–1500 Hz) single-unit waveforms and their corresponding ACGs.

### Acute in vivo neural stimulation

The 5-µm-diameter microneedle electrodes also enabled intracortical electrical stimulation. For local stimulation, two Si microneedle electrodes spaced 300 µm apart were inserted into layer 2/3 of the mouse S1B, while neuronal activity in the corresponding projection area of the primary motor cortex (M1, layer 5) ^34^ was recorded using a conventional electrode (Fig. 4a). Bipolar stimulation was applied using biphasic pulses with a pulse width of 50 µs. Figure 4b shows representative responses recorded in M1 during stimulation of S1B at varying stimulation current amplitudes. Raster plots of sorted single units and peristimulus time histograms (PSTHs) confirm the stimulus-evoked activity. The neuronal origin of these responses was further supported by administration of lidocaine (sodium channel blocker), which suppressed the evoked activity (Extended Data Fig. 4). Notably, the firing rate at ∼20 ms after stimulus increased with increasing stimulation current amplitude up to 200 µA, whereas the lowest stimulus current of 120 µA elicited responses near the activation threshold (Fig. 4c). The SNR of the sorted single-unit activity remained nearly constant across stimulation currents (Fig. 4d). These results demonstrate that the bioelectronic interface supports effective intracortical stimulation while enabling stimulation-intensity-dependent activation of neuronal circuits.

**Fig. 4:**
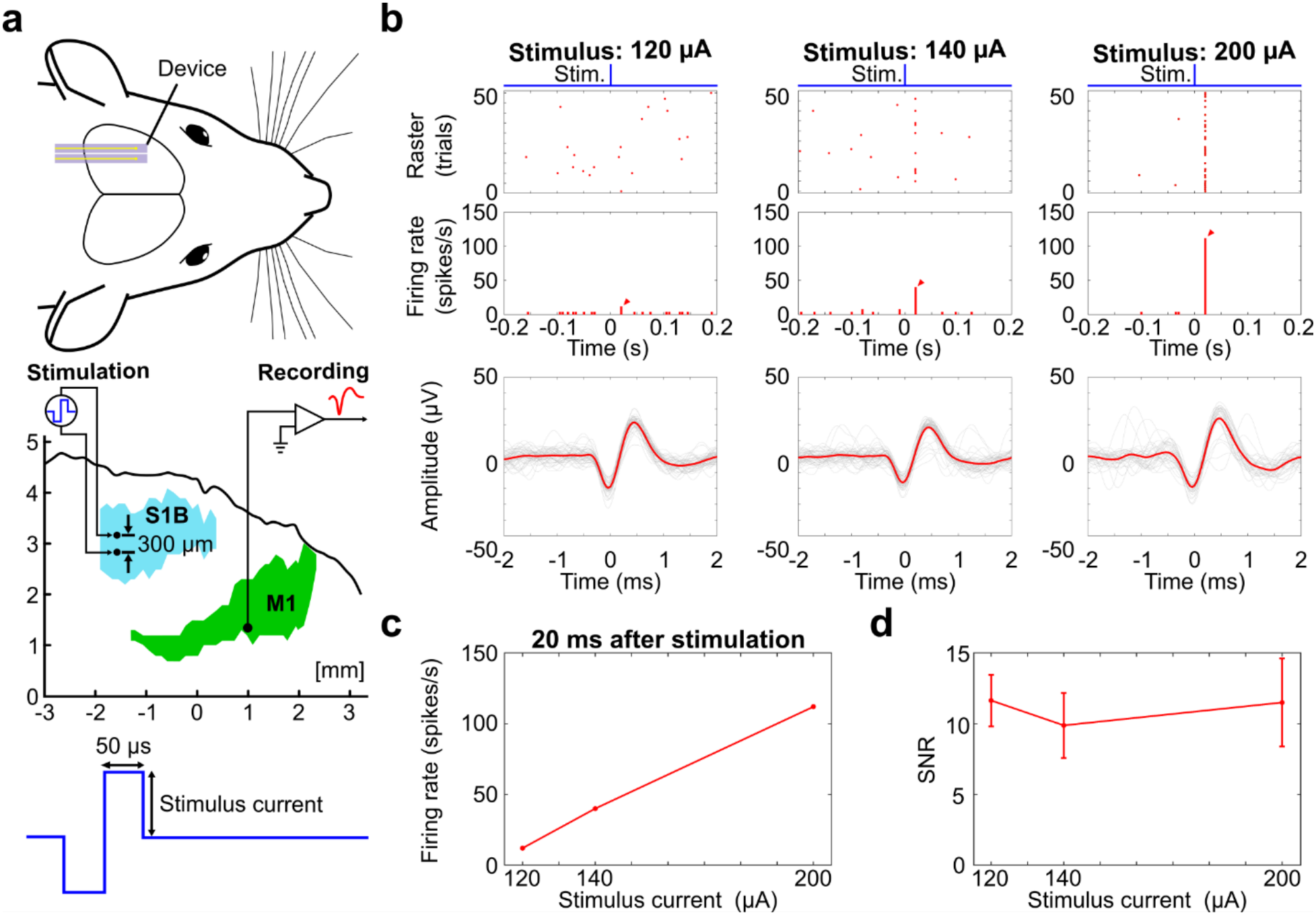
Acute in vivo neural stimulation using Si microneedle electrodes. **a**, Schematic diagrams showing placement of two Si microneedle electrodes for bipolar stimulation in S1B and the stimulation waveform. Biphasic pulses (50 µs per phase) were delivered at different current amplitudes. The two Si microneedle electrodes were positioned at a 300-µm pitch. Neural responses were recorded from M1 using a conventional electrode. **b**, Raster plots, PSTHs (5-ms bin width), and average single-unit waveforms recorded at stimulus currents of 120, 140, and 200 µA. **c**, Firing rate measured 20 ms after stimulation (corresponding to the PSTH peak) as a function of stimulus current amplitude. **d**, SNR of single-unit activity at each stimulus current.

### Chronic in vivo neural recording stability

Although array configurations were used to demonstrate acute recording and stimulation performance, chronic recording stability was evaluated using single-channel Si microneedle electrodes to focus on long-term electrode–tissue interactions. Chronic *in vivo* neural recordings were conducted in mice (*n* = 6). To obtain visual responses, a single-channel Si microneedle electrode was implanted into the primary visual cortex (V1) (Fig. 5a). Figure 5b shows the time course of the impedance of the implanted Si microneedle electrodes, which remained relatively stable throughout chronic implantation. Together with the limited glial responses observed in the histological analyses, these results suggest that the electrode–tissue interface maintained stable impedance during chronic implantation. Visual stimulation to the mouse using white light-emitting diodes (LEDs) yielded evoked responses from V1. All implanted Si needles enabled neuronal recordings from 1 day after implantation throughout the recording period. Figure 5c shows temporal changes in sorted single-unit waveforms obtained from all mice, demonstrating longitudinal single-unit recording for up to 316 days in the longest implantation.

**Fig. 5:**
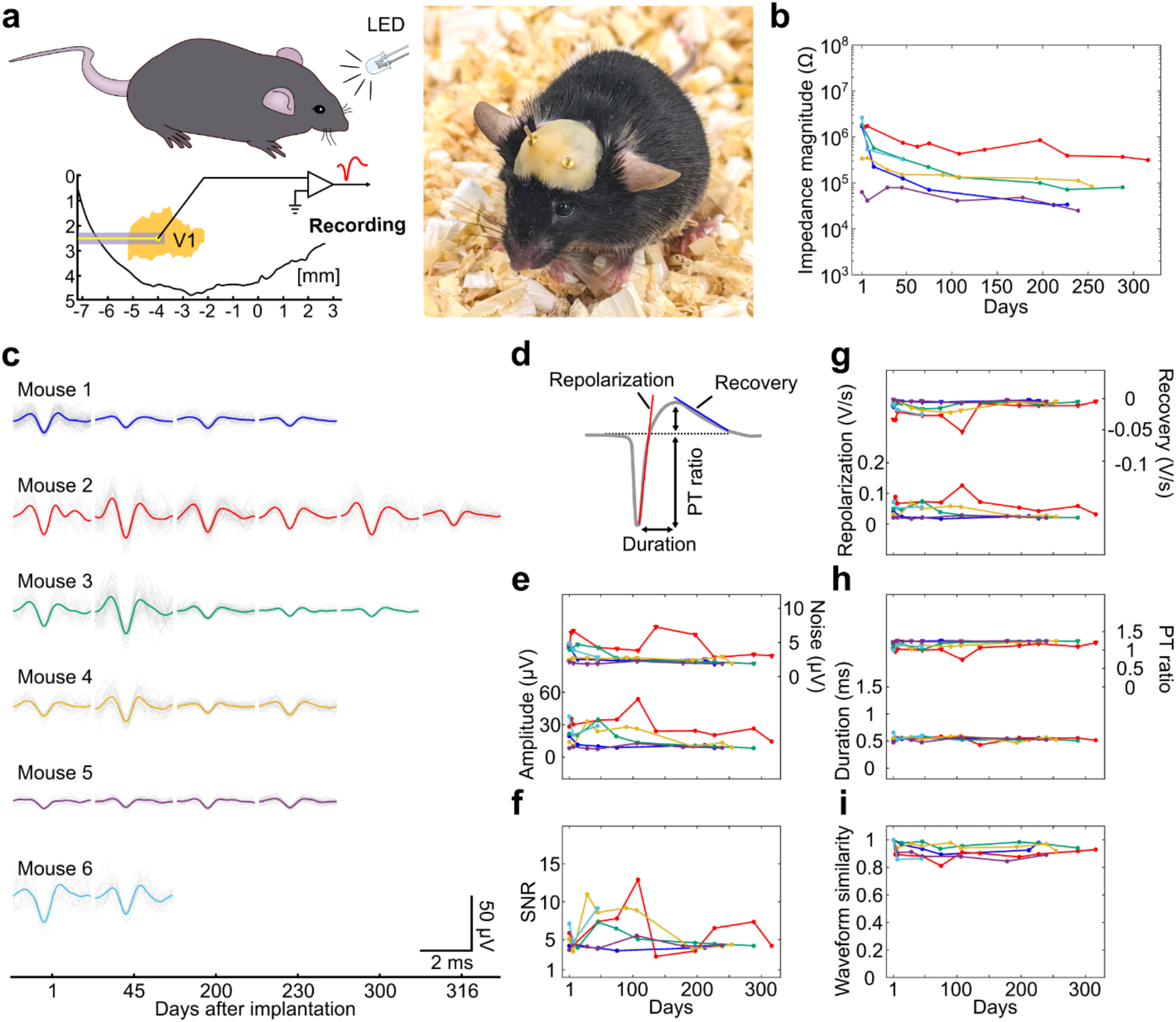
Chronic *in vivo* neural recording from the mouse visual cortex. **a**, Schematic of the chronic recording setup and implantation of a single-channel Si microneedle electrode in the primary visual cortex (V1). Photograph of an implanted mouse. **b**, Impedance magnitudes of implanted electrodes measured at 1 kHz throughout the implantation period in six mice (*n* = 6 mice). **c**, Representative average single-unit action potential waveforms recorded over time from each mouse. **d**, Schematic illustrating the waveform parameters used for quantitative analysis. **e– i**, Quantitative analysis of waveform properties, including amplitude and baseline noise (**e**), SNR (**f**), repolarization and recovery slopes (**g**), duration and PT ratio (**h**), and waveform similarity relative to day 1 (**i**).

Quantitative analyses of sorted single-unit waveform properties further confirmed stable recording quality over time (Figs. 5d–i) ^21,35,36^. The SNR, calculated from the waveform amplitude and baseline noise (Fig. 5e), remained consistently above 2.5 across all mice (Fig. 5f), suggesting minimal degradation of the electrode–tissue interface over the recording period. Waveform features, including repolarization and recovery slopes, showed no marked changes (Fig. 5g), and the duration and peak-to-trough (PT) ratio remained stable (Fig. 5h). Waveform similarity relative to day 1 remained high throughout the recording period, with Pearson correlation coefficients consistently above 0.7 (Fig. 5i), indicating high similarity in waveform shapes across days. The longitudinal stability of these waveform features further supports stable long-term single-unit recordings, suggests the feasibility of longitudinal single-unit tracking, and is consistent with preservation of the electrode–tissue interface over time.

## Discussion

We developed a tissue-adaptive bioelectronic interface based on ultrasmall Si microneedle electrodes integrated into a flexible substrate. This design substantially reduces the volume of material implanted within brain tissue while conforming mechanically to the cortical surface, which may minimize tissue displacement and support stable neuron–electrode coupling during chronic implantation. The Si microneedles were fabricated by VLS growth, which provides precise control over needle dimensions while remaining compatible with batch microfabrication. The resulting scalable architecture supports customizable array layouts with controlled needle number, position, and spacing, allowing adaptation to different recording requirements. The needle length was set to 400 µm to target cortical layer 4 in the mouse brain and can be extended to millimeter-scale needles for interfacing with deeper brain regions ^24,28,37^. Furthermore, vapor-phase deposition on the needle sidewalls during VLS growth produces a tapered needle geometry (∼2.2-µm tip and ∼29-µm base diameters), providing sufficient mechanical strength for tissue insertion without additional mechanical supports ^19,38^. This geometry combines a mechanically robust needle body with an ultrasmall penetrating tip that minimizes tissue damage. Further reduction in tissue damage may be achieved by using smaller needles using a smaller catalyst size during VLS growth. A promising design strategy for future intracortical interfaces is to combine a nanoscale needle tip with a mechanically robust microscale needle body ^39–41^. Furthermore, the scalability of the VLS growth process provides a basis for developing higher-channel-count and density arrays for future bioelectronic interfaces.

Immunohistochemical analysis showed that tissue response to the 5-µm-diameter Si microneedle electrode was significantly lower than that observed with a conventional 50-µm-diameter tungsten electrode and comparable to that in non-implanted (sham-operated) tissue. These findings suggest that the small footprint of the Si microneedle may reduce tissue disruption during insertion and limit the tissue response to the implanted electrode over time ^4,23,42^. Consistently, the neuronal density, acute microglial response, and astrocytic responses around the Si microneedle were comparable to those in sham-operated tissue, suggesting that the native cortical microenvironment was largely maintained over the examined implantation periods^8,10,18,43,44^. Future reductions in tissue responses may be achievable by replacing the rigid Si–based microneedle with a more compliant microneedle fabricated from a flexible material ^45^. Previous generations of this technology employed Si microneedle electrodes integrated into a thick, rigid, Si substrate ^28,29,46,47^, which was replaced with a flexible parylene film substrate in this study (Fig. 1). The flexible parylene substrate did not induce significant structural deformation at the cortical surface and provided a floating configuration that allows the microneedles to follow tissue motion, potentially reducing tissue responses associated with tissue micromotion and mechanical mismatch at the electrode–tissue interface. Together, these findings support that limiting tissue disruption helps preserve the native neural microenvironment, providing a biological basis for stable long-term bioelectronic integration.

We demonstrated acute in vivo multisite recording in the mouse cortex (S1B) using a 16-channel Si microneedle electrode array. The 5-µm-diameter Si microneedles penetrated the cortex without dura removal, thereby minimizing tissue disruption while avoiding the additional risks associated with dura removal, including bleeding and infection ^10,18,42^. The 16-channel array enabled high-density lateral mapping of intracortical LFPs and spike activity across a 600 × 600 µm² cortical region, demonstrating high-spatiotemporal-resolution mapping of intracortical neural activity. Although the total number of isolated single units was lower than that reported for some devices, such as Michigan-style probes with multiple recording sites along each shank, our microneedles yielded a higher number of units per recording site (∼1.37) ^42^. This relatively high unit yield per recording site suggests that the ultrasmall needle-tipped electrodes can efficiently detect activity from nearby neurons. In contrast, Michigan-style planar probes with recording sites located on only one side of the shank may have limited access to high-quality neuronal signals on the opposite side of the probe ^48^. The recording density reached ∼61 units/mm^2^ over the cortical area and could be further increased by reducing the electrode pitch below 200 µm. We have previously demonstrated a minimum needle pitch of 80 µm ^41^, indicating the potential for substantially higher-density bioelectronic interface arrays than those demonstrated here. Together, these capabilities enable scalable array architectures with customizable layouts for spatial mapping of cortical activity across different applications.

In addition, the Si microneedle electrodes enable intracortical stimulation, establishing a minimally invasive bidirectional bioelectronic interface. Bipolar pulses delivered through two Si needle electrodes in S1B evoked neuronal activity recorded from M1, with firing rates increasing in a stimulus intensity-dependent manner, demonstrating controllable activation of neural circuits (Figs. 4b, c). Importantly, the SNR of recorded unit activity remained stable across stimulus currents (Fig. 4d), suggesting negligible stimulus-induced noise while maintaining high-quality stimulation and recording. The minimal tissue responses observed histologically, together with the stable electrode–tissue interface, may contribute to consistent stimulation performance. Given the ultrasmall diameter and close pitch of the Si microneedles (e.g., 300 µm), these results suggest the potential for localized cortical stimulation. Although future studies are required to evaluate long-term stimulation stability and spatial selectivity under chronic implantation, these findings demonstrate the feasibility of tissue-adaptive bidirectional bioelectronic interfaces combining intracortical stimulation with stable neural recording.

The tissue-adaptive Si microneedle interface supported stable long-term neural recordings throughout chronic implantation. Chronic recording stability depends not only on minimizing acute insertion-induced damage but also on minimizing chronic tissue responses associated with tissue micromotion and mechanical mismatch at the tissue–electrode interface. Consistent with the limited glial responses observed in the immunohistochemical analysis, the relatively stable electrode impedance during implantation suggests limited glial encapsulation, thereby preserving recording quality ^44,49^. Clear stimulus-evoked neuronal responses and isolated single unit activity were maintained from the first day post-implantation through 316 days, demonstrating long-term recording capability ^10,15–17,19,50,51^. Importantly, the SNR remained stable throughout chronic implantation, reflecting preserved spike amplitudes and a stably low noise floor. This SNR stability was consistent with minimal glial responses and limited impedance drift at the tissue–electrode interface, supporting reliable single-unit isolation over extended durations. The high similarity of single-unit waveforms over time further suggests limited changes in the recorded neuronal population following implantation and limited relative displacement between the electrode and neurons throughout chronic implantation ^21,45,52^. Together, these findings demonstrate that the tissue-adaptive interface supports stable long-term bioelectronic integration with cortical tissue while preserving both structural and functional tissue integrity.

The tissue-adaptive architecture provides a basis for developing long-term implantable bioelectronic interfaces while preserving the native tissue microenvironment. The minimally invasive, tissue-adaptive intracortical bioelectronic interface provides a promising platform for future BMI and BCI applications, with the potential to reduce tissue damage associated with electrode implantation. Because of its bidirectional functionality for neural recording and stimulation, the device also holds potential for therapeutic neural interfaces targeting neurological disorders such as epilepsy ^53^. Furthermore, the minimally invasive electrode design may enable stable chronic electrophysiological studies in vulnerable animal models, including neonatal and aged mice ^54^, as well as disease models with fragile tissue conditions, such as diabetes ^29^. Beyond in vivo applications, the small electrode dimensions and flexible substrate may also offer opportunities for electrophysiological studies of ex vivo neural tissues and in vitro neural models, including three-dimensional organoids ^55–57^, by enabling access to local neuronal activity within these preparations. The stable interface may also facilitate longitudinal evaluation of pharmacological interventions through chronic neural recordings ^58–60^. More broadly, the combination of scalable fabrication, tissue-adaptive architecture, and bidirectional functionality establishes a platform for future implantable bioelectronic systems.

## Conclusion

In summary, we developed a tissue-adaptive intracortical bioelectronic interface based on VLS-grown Si-microneedle electrodes with diameters of 5 µm, integrated into a highly conformable thin-film substrate. The ultrasmall microneedles minimized tissue responses to levels comparable to those in non-implanted tissue. Arrays comprising 400-µm-long microneedles with 200-µm pitch enabled high-density lateral mapping of intracortical LFPs and single-unit activity. The platform also enabled intracortical electrical stimulation while maintaining stable neural recording, establishing a bidirectional bioelectronic interface. The tissue-adaptive interface supported stable chronic neural recordings for up to 316 days, with waveform similarity indicating the feasibility of longitudinal single-unit tracking. Combined with the scalability of the Si growth and microfabrication process, these characteristics establish a platform for future implantable bioelectronic systems requiring stable long-term integration with neural tissue.

## Methods

### Ethics statement

All experimental procedures were approved by the Committee for the Use of Animals at the Toyohashi University of Technology, and animal care was conducted in accordance with the Standards Relating to the Care and Management of Experimental Animals (Notification No. 6, March 27, 1980, Prime Minister’s Office of Japan).

### Fabrication

The flexible-substrate-integrated microneedle electrode array was fabricated using Au-catalyzed VLS growth of single-crystalline Si, followed by microfabrication processes ^26,46,52^. The process began with a (111)-Si substrate (n-type, resistivity <10 Ω·cm) with a 1-μm-thick thermally grown silicon oxide (SiO₂) layer. The SiO₂ layer was selectively etched using buffered hydrofluoric acid, and 200-nm-thick, 6-μm-diameter catalytic-Au dots were patterned on the layer by evaporation followed by lift-off. Si microneedles with a tip diameter of <2.5-µm and length of 400 µm were grown by Au-catalyzed VLS growth using disilane (Si₂H₆) with phosphine (PH_3_) as the gas source at 1.5 × 10^−3^ Pa and 830°C for 3 h ^26^. The grown Si microneedles and substrate were conformally coated with a 5-µm-thick parylene-C layer (PDS2010, Labcoter, SCS, USA), then the parylene surrounding the needles was subsequently removed by oxygen (O_2_) plasma etching. After depositing 1-µm-thick parylene around the Si needles, needle metallization and device interconnection were formed by sputtering Au (180 nm) with a titanium (Ti) adhesion layer (20 nm), followed by lift-off. The metalized device was then encapsulated with an additional 5-µm-parylene-C layer. The microneedle tips were subsequently exposed by O_2_ plasma etching. Finally, the parylene film was released from the Si substrate using ethanol, while the bases of the Si microneedles were mechanically fractured. To reduce the electrical impedance of the microneedle electrode, the Au tips of the needles were electroplated using Pt black [10 g of H_2_PtCl_6_·6H_2_O, 0.1 g of Pb·(CH_3_COO)_2_·3H_2_O, and 300 mL of diluted water] ^27,28,46^.

### Immunohistochemistry

Adult C57BL/6 mice (20–30 g in weight, Japan SLC, Japan) underwent 2-mm craniotomy over the right primary visual cortex (V1; anterior–posterior (AP) = –4.0 mm, medial–lateral (ML) = 2.5 mm) for implantation of single-channel Si microneedle electrodes. Tungsten wires (50 µm in diameter) were implanted in the contralateral hemisphere for comparison, and sham-operated mice underwent craniotomy only. At designated time points post-implantation (4 days for Iba1, 14 days for GFAP, and 30 days for NeuN labeling), mice were deeply anesthetized with urethane (10% solution, 200 µL/10 g body weight). The animals were then perfused with 0.1 M phosphate buffer solution (PB), followed by perfusion fixation with 4% paraformaldehyde, and the brains were extracted.

Brains were sectioned using a vibratome (LinearSlicer PRO7, DOSAKA EM, Japan). Sections for NeuN, Iba1, and GFAP labeling were cut perpendicular to the electrode insertion direction, while sections for assessing cortical deformation under parylene films were cut coronally at the center of the craniotomy. The extracted sections were permeabilized in 1 mL of phosphate-buffered saline containing 0.4% Triton X-100 for 2 h, followed by blocking in 1 mL of phosphate-buffered saline containing 0.1% Triton X-100 and 1% fetal bovine serum for 2 h. Subsequent steps were performed on slide glasses.

For neuronal labeling, the sections were incubated with primary anti-NeuN antibody (EPR12763; ab279297, Abcam, UK; 1:500) for 12 h at 4°C, followed by donkey anti-rat IgG Alexa Fluor 647 secondary antibody (ab150151, Abcam, UK; 1:500) and DAPI (FUJIFILM Wako Pure Chemical, Japan; 1:50,000) for 3 h at room temperature. For astrocyte labeling, sections were incubated with anti-GFAP-Cy3 (Merck Millipore, USA; 1:100) for 12 h at 4°C, followed by DAPI for 3 h at room temperature. For microglia labeling, sections were incubated with anti-Iba1 (FUJIFILM Wako Pure Chemical; 1:500) for 12 h at 4°C, followed by goat anti-rabbit IgG (H + L) highly cross-adsorbed secondary antibody conjugated to Alexa Fluor 488 (Thermo Fisher Scientific, USA; 1:500) and DAPI for 3 h at room temperature.

Images were acquired using a confocal microscope (Nikon A1Rsi-TY1) with the NIS-Elements software (version 4.50). Quantifications of NeuN, Iba1, and GFAP-labeled sections were performed using ImageJ for background subtraction and thresholding. NeuN labeling was quantified by counting neuronal cells at 10 µm intervals from the electrode center, whereas the Iba1 and GFAP fluorescence intensities were measured at 10-µm intervals from the electrode surface. Cortical surface deformation under parylene films was quantified and compared with sham-operated controls.

### Acute in vivo neural recording

For acute in vivo recordings, wild-type C57BL/6 mice (20–30 g in weight, Japan SLC, Japan) were anesthetized with urethane-based solution (0.5% chlorprothixene at 0.10 mL/10 g of body weight and 10% urethane at 0.05 mL/10 g of body weight). After the head of a mouse was fixed with a stereotaxic apparatus (SR-50, Narishige, Tokyo, Japan), a craniotomy (1–3 mm in diameter) was performed over the right primary somatosensory cortex (S1B; AP = –1.0 mm, ML = 3 mm). The Si microneedle electrode device was temporarily mounted onto a micromanipulator (MO-10, Narishige) using polyethylene glycol and positioned over S1B. Saline was applied to dissolve the polyethylene glycol, leaving the device resting on the cortical surface.^47^ A stainless-steel screw was drilled into the skull over the right primary visual cortex (V1; AP = –4 mm, ML = 2.5 mm) as the reference electrode. During recording, principal mouse whiskers were stimulated with an electromagnetic vibrator. Signals recorded from the electrode device were differentially amplified (ZC64, Tucker-Davis Technologies, Alachua, USA, 10^14^ Ω input impedance) and bandpass filtered (0.35 Hz–7.5 kHz). The amplified signals were routed to a preamplifier/digitizer (PZ2, Tucker-Davis Technologies) and digital signal processor (RZ2, Tucker-Davis Technologies).

### Intracortical electrical stimulation

Acute intracortical stimulation was performed using bipolar Si microneedle electrodes. The impedance of each Si microneedle electrode was reduced to ∼50 kΩ by Pt black coating ^27,28^. Mice (wild-type C57BL/6, 20–30 g in weight, Japan SLC) were anesthetized with a urethane-based solution (0.5% chlorprothixene at 0.10 mL/10 g of body weight and 10% urethane at 0.05 mL/10 g of body weight) and placed on a stereotaxic apparatus (SR-50, Narishige, Tokyo, Japan). A craniotomy (∼3 mm in diameter) was performed over the left primary somatosensory cortex barrel field (S1B; AP = –1.5 mm, ML = 3.3 mm). For bipolar stimulation, pairs of microneedles spaced 300 µm apart were mounted on a micromanipulator (MO-10, Narishige) and inserted into S1B with a depth of 100–300 µm from the cortical surface, targeting layer 2/3 ^34^.

Electrical stimuli were delivered by a constant-current stimulus isolator (SS-203J, Nihon Kohden, Japan) using a stimulator (SEN-3401, Nihon Kohden). Charge-balanced biphasic square-wave pulses were applied, consisting of a cathodic phase immediately followed by an anodic phase (50 µs per phase) to prevent net charge accumulation at the electrode–tissue interface. Stimuli were delivered as single current pulses with amplitudes of 120, 140, and 200 µA. Evoked neuronal activity was recorded from the left primary motor cortex (M1; AP = 1 mm, ML = 1 mm; craniotomy with ∼2-mm-diameter) using a commercial tungsten electrode (TM31A10, WPI, USA; 1 MΩ at 1 kHz). The tungsten electrode was inserted to a depth of 500 µm, targeting cortical layer 5 ^34^. Recorded signals were differentially amplified (ZC64, Tucker-Davis Technologies; 10^14^ Ω in input impedance) and bandpass filtered (0.35 Hz–7.5 kHz). The amplified signals were routed to a preamplifier/digitizer (PZ2, Tucker-Davis Technologies) and digital signal processor (RZ2, Tucker-Davis Technologies) for acquisition.

### Chronic in vivo neural recording

For chronic *in vivo* recordings, wild-type C57BL/6 mice (20–30 g, Japan SLC) were anesthetized with isoflurane and placed in a stereotaxic apparatus (SR-50, Narishige). A 3-mm craniotomy was performed over the left primary visual cortex (V1; AP = −4 mm, ML = 2.5 mm), and reference electrodes (Au pins) were implanted in right S1B (AP = −1 mm, ML = 3 mm). The implant electrode device was covered with a gelatin sponge (Spongel, LTL Pharma, Japan) and dental cement (UNIFAST III, GC, Japan). During recording, mice were sedated with intraperitoneal chlorprothixene (0.5% solution, 100 μL/10 g of body weight), and visual stimulation was applied using a white LED for 0.5 s at 3-s intervals through an Arduino Uno R3 control board (Arduino, Italy), with the stimulus timing synchronized to signal acquisition. Signals recorded from the electrode were differentially amplified (RHD2164, Intan Technologies, 13 MΩ input impedance at 1 kHz) with bandpass filters (0.1 Hz–7.5 kHz) and then digitized. Following signal amplification, the signals were routed to a digital signal processor (RHD USB Interface Board, Intan Technologies, Los Angeles, USA) for offline analysis. Spike signals were bandpass filtered at 500–1500 Hz. Single-unit activity was first extracted using Kilosort4 and then manually curated in Phy2 ^33^. The SNR was calculated as the ratio of the mean waveform amplitude to the standard deviation of noise measured during the pre-stimulus window (−0.4 to −0.1 s). Repolarization and recovery slopes were determined from the falling and rising phases of each average single-unit waveform, respectively. Duration and peak-to-trough (PT) ratio were calculated from the average waveforms per unit. Waveform similarity across days was evaluated using Pearson’s correlation coefficient relative to day 1. Chronic recordings were obtained from 1 day after implantation up to 316 days.

## Acknowledgments

This work was supported by the Japan Society for the Promotion of Science (JSPS) Grants-in-Aid for Scientific Research (KAKENHI) (20H00244, 24H00315, and 19KK0365 to T.K.; 25K17928 to K.Y.; 24K15724 and 25K22680 to R.N.; 20H00614 to R.N. and K.K.), the Adaptable and Seamless Technology Transfer Program through Target-driven R&D (A-STEP) of the Japan Science and Technology Agency (JST) (JPMJTR23RK to T.K.), and the Japan Agency for Medical Research and Development (AMED) (JP24ym0126814 to T.K.). T.K. was supported by the Nagai Foundation for Science & Technology and the Gendered Innovation Research Grant from Toyohashi University of Technology. R.N. was supported by the Hibi Science Foundation. R.N., T.K., and K.K. were supported by the IRES2 Open Innovation Project. H.S. was supported by JST through the Program for the Establishment of University Fellowships toward the Creation of Science and Technology Innovation (JPMJF2121).

## Author contributions

Conceptualization: KY, TK Methodology: KY, TN, TK

Investigation: KY, KSa, TN, JK, SS, KSu Visualization: KY, HS, TK

Funding acquisition: KY, RN, KK, TK Project administration: RN, KK, TK Supervision: TK

Writing–original draft: KY, TK

Writing–review & editing: KY, HS, RN, KK, TK

## Competing interests

Authors declare that they have no competing interests.

## Data availability

The data that support the findings of this study are available from the corresponding author upon reasonable request.

## Code availability

The code used in this study is available from the corresponding author upon reasonable request.

---

**Extended Data Fig. 1:**
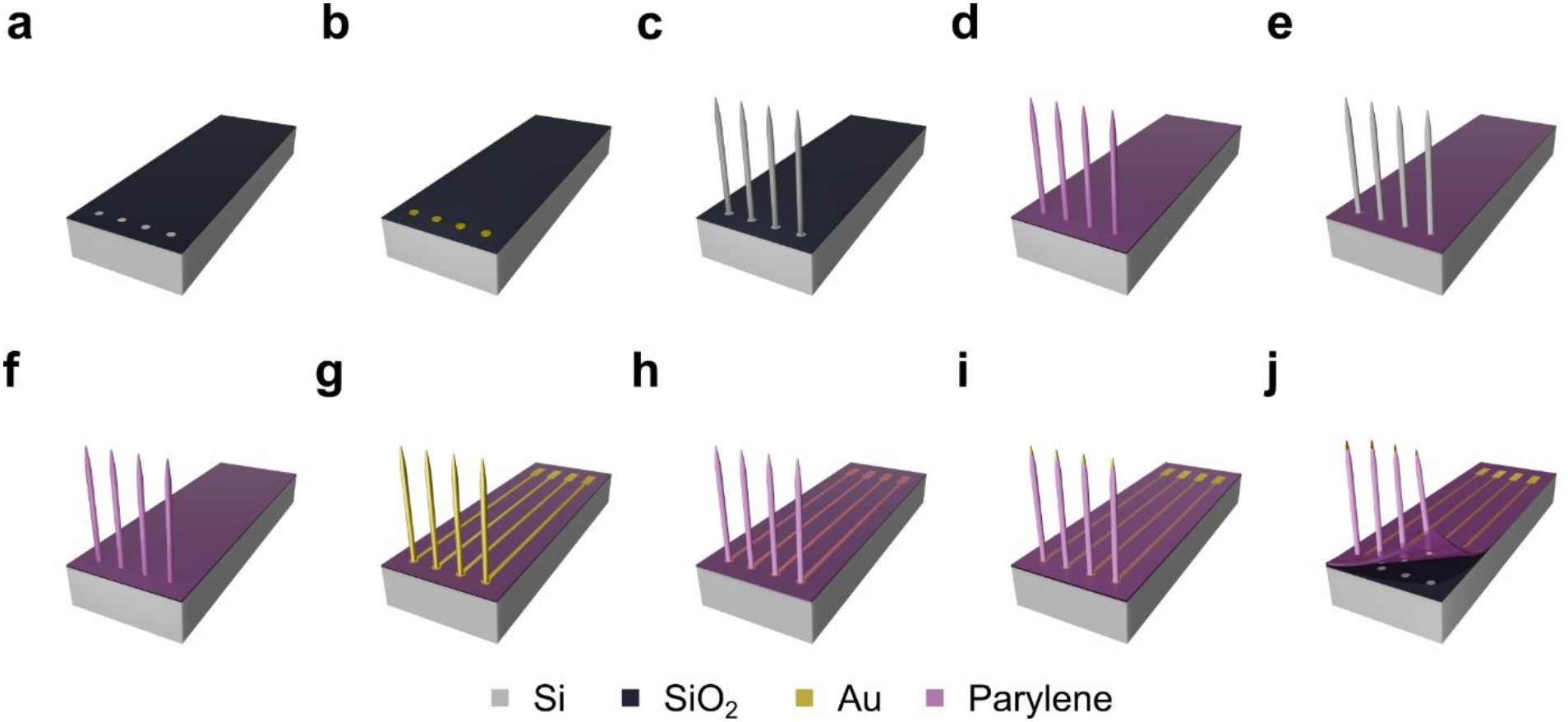
Fabrication process of Si microneedle electrode array. **a**, A silicon dioxide (SiO₂) layer was thermally grown on a (111) Si substrate (n-type, resistivity <10 Ω·cm), followed by selective etching of the SiO_2_ layer using buffered hydrofluoric acid. **b**, Catalytic Au dots (200 nm in thickness, 6 µm in diameter) were patterned by evaporation, followed by lift-off. **c**, Si microneedles were grown via Au-catalyzed VLS growth using disilane (Si₂H₆) with phosphine (PH₃) as the dopant gas at 1.5 × 10⁻³ Pa and 830°C for 3 h. **d**, The microneedles and substrate were conformally coated with a 5-µm-thick parylene-C layer to form a flexible substrate. **e**, Parylene-C surrounding the microneedles was selectively removed by oxygen plasma etching. **f**, A 1-µm-thick parylene-C layer was deposited to electrically insulate the microneedles. **g**, Metallization of the microneedles and formation of device interconnections were performed by sputtering Au (180 nm) with a Ti adhesion layer (20 nm), followed by lift-off. **h**, The device was encapsulated with an additional 5-µm-thick parylene-C layer. **i**, Microneedle tips were exposed by oxygen plasma etching. **j**, The processed device was released from the Si substrate using ethanol while mechanically fracturing the microneedle bases.

**Extended Data Fig. 2:**
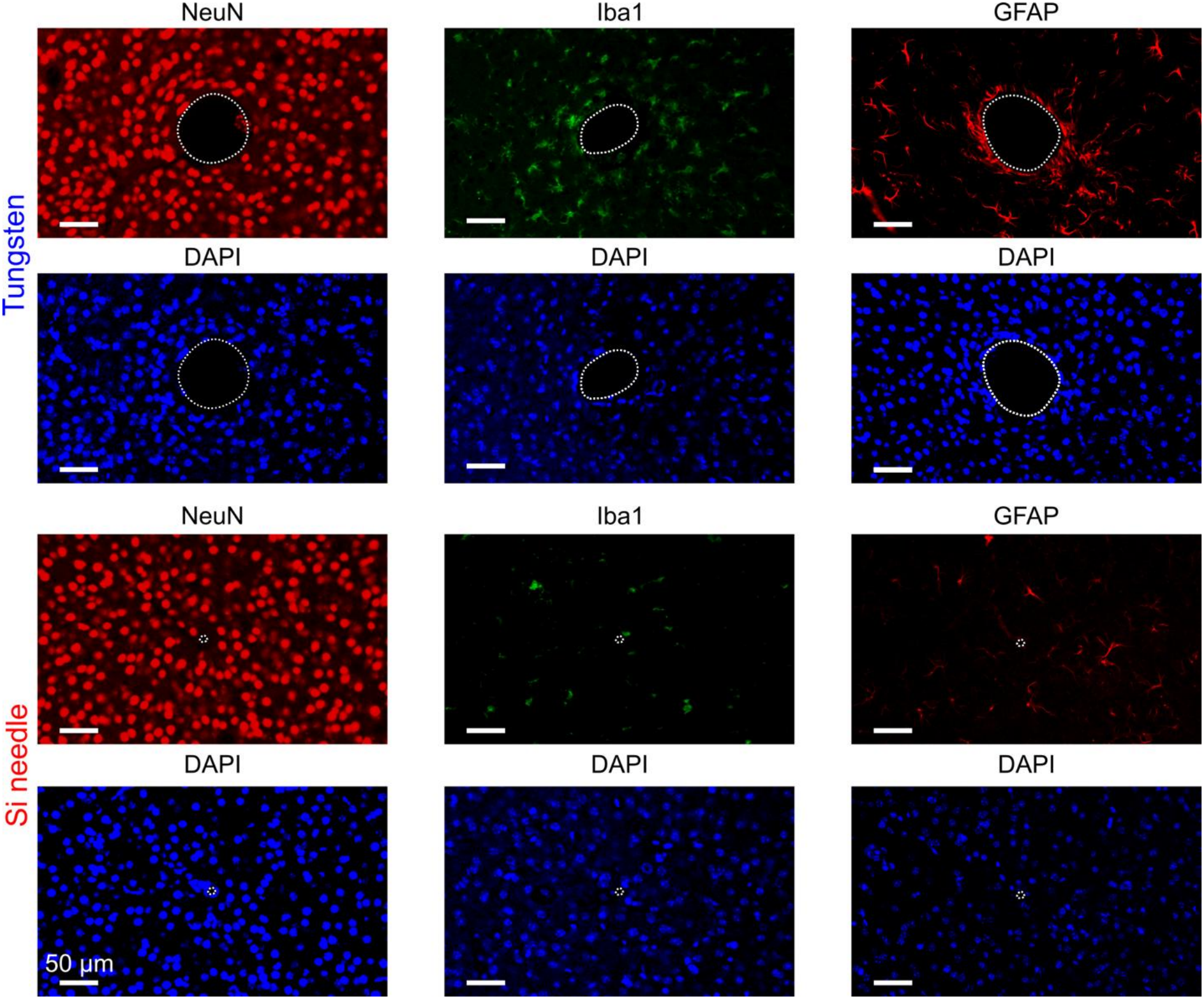
Confocal images of cortical tissue with additional DAPI nuclear staining. Confocal images corresponding to Figs. 2b, d, and f with additional DAPI staining to visualize cell nuclei. Images show cortical tissue (tangential sections) following implantation of tungsten wire and Si microneedle electrodes. NeuN, Iba1, and GFAP immunostaining was performed 30, 4, and 14 days after implantation, respectively. DAPI staining is shown separately below each corresponding immunostaining image. Brightness and contrast are adjusted linearly for visualization.

**Extended Data Fig. 3:**
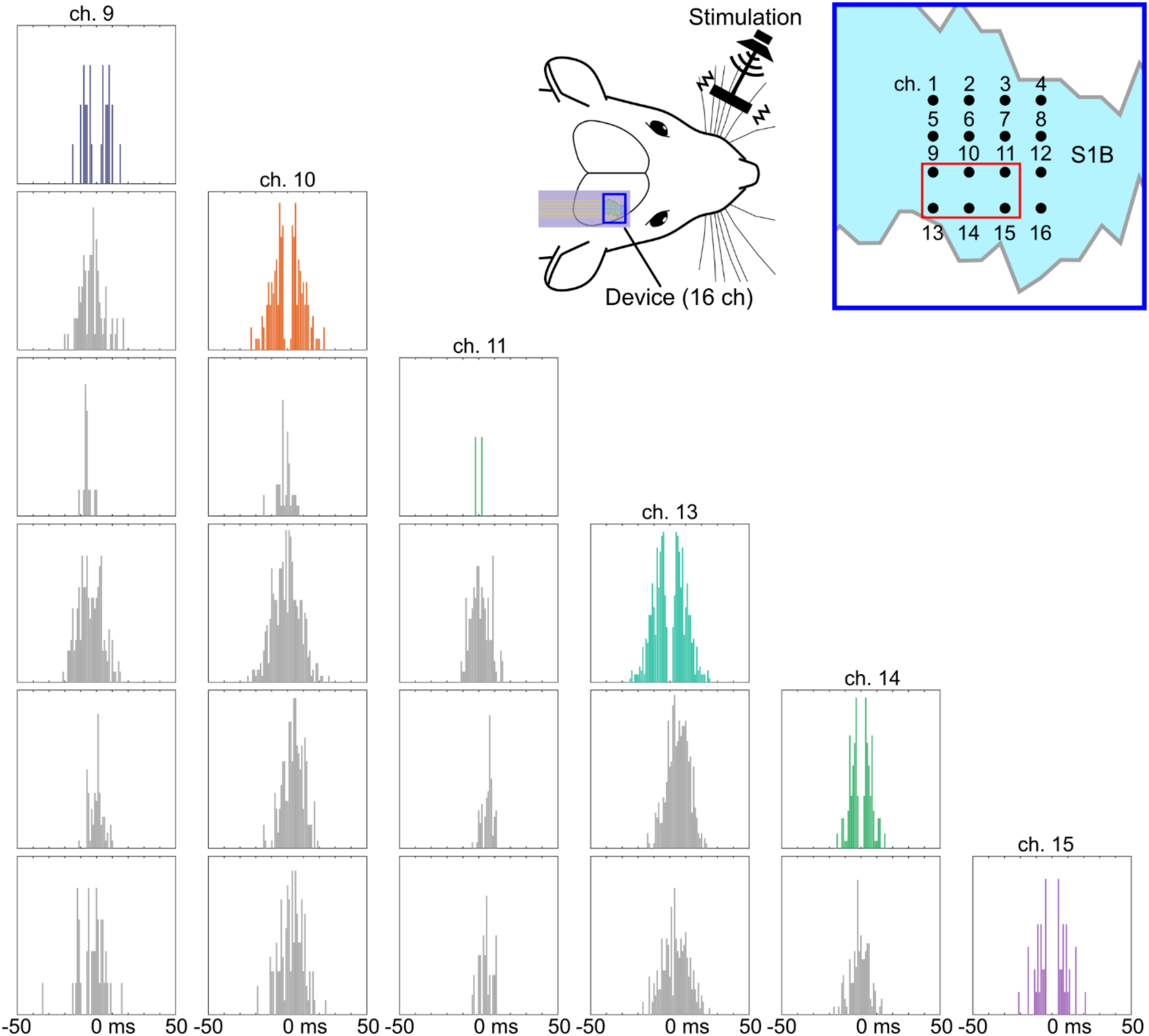
Auto- and cross-correlograms of representative single units. Schematic of the Si microneedle electrode array implanted in the primary somatosensory cortex (S1B). The red box indicates six (9, 10, 11, 13, 14, and 15) channels selected for analysis. One representative single unit was selected from each of the six channels for analysis. The matrix shows six isolated single units, with diagonal elements representing the unit ACGs (colored plots) and off-diagonal elements representing the CCGs between units (gray plots).

**Extended Data Fig. 4:**
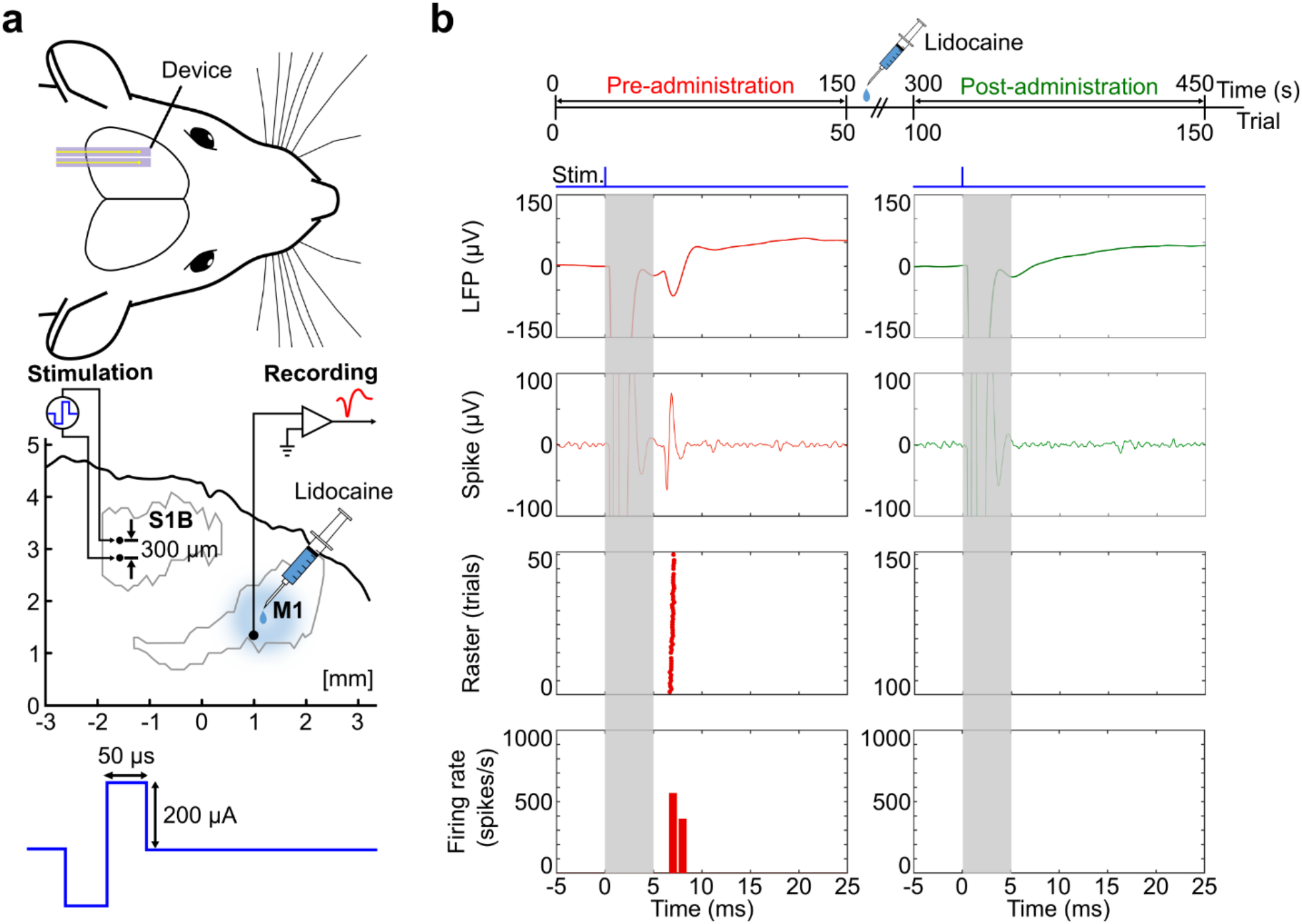
Pharmacological blockade of neuronal activity. **a**, Schematic of experimental setup showing placement of two Si microneedle electrodes for bipolar stimulation in S1B and stimulus waveform. Biphasic current pulses (50 µs per phase, 200 µA) were applied. The Si needle electrode pitch was 300 µm. Neuronal activity was recorded from M1 using a conventional electrode. **b**, Neural responses recorded in M1 before and after lidocaine administration during stimulation at 200 µA, corresponding to the maximal current used in the main text. Data include the stimulus timing, trial-averaged LFP (1–300 Hz), single-trial spike traces (500–1500 Hz), raster plots of sorted single units, and PSTHs (1-ms bin width). Gray shading indicates the time window affected by stimulus artifacts (0–5 ms) immediately following the stimulus pulse.

## Notes

### Competing Interest Statement

The authors have declared no competing interest.

